# Nutrient stress-driven astaxanthin accumulation and antioxidant response dynamics in *Haematococcus lacustris*

**DOI:** 10.64898/2026.12.15.774149

**Authors:** Sara Ghasemi, Elham Mohajel Kazemi, Somayeh Zarezadeh, Ali Movafeghi

**Affiliations:** Department of Plant, Cell and Molecular Biology, Faculty of Natural Sciences, University of Tabriz, Tabriz, Iran; Nuclear Agriculture School, Nuclear Science and Technology Research Institute, Atomic Energy Organization of Iran, Karaj, Iran

**Keywords:** Astaxanthin, *Haematococcus lacustris*, Nutrient limitation, Carotenoids, Antioxidant enzymes, Oxidative stress

## Abstract

*Haematococcus lacustris* (Gir.-Chantr.) Rostaf. (syn. *H. pluvialis* Flot.) is a leading natural source of astaxanthin, a high-value ketocarotenoid with strong antioxidant activity. Nutrient stress is a classic trigger of astaxanthin accumulation, but severe limitation often sacrifices biomass for pigment. Here we examined how graded nutrient limitation balances growth, pigment accumulation, and antioxidant defense in *H. lacustris*. Cultures were grown for 14 days in Bold’s Basal Medium diluted to 1/2, 1/3, 1/4, and 1/5 of its standard nitrogen and phosphorus concentration. Increasing stress progressively shifted resources from growth toward photoprotection and secondary metabolism. Under severe limitation, cell numbers continued to rise while biomass accumulation was constrained, indicating a population-level survival response. Moderate stress instead drove substantial pigment remodeling, with chlorophyll *b* decreasing by 49% and total carotenoids approaching 10 mg g^-1^ fresh weight (FW) in 1/4-strength medium. CAT and APX activities exhibited transient increases, whereas SOD and POD activities remained elevated under nutrient stress. Concurrently, carotenoid and astaxanthin accumulation increased, suggesting the involvement of both enzymatic and non-enzymatic antioxidant defenses in the response to nutrient stress. By day 14, astaxanthin in nutrient-diluted cultures exceeded the control by up to 2.7-fold, with the 1/5 and 1/4 treatments giving the highest contents. The 1/2 dilution offered the best compromise, combining substantial astaxanthin accumulation with the highest biomass retention among the stressed cultures. These findings show that mild-to-moderate nutrient dilution is a simple, cost-effective route to enhanced astaxanthin production and a practical, scalable strategy for industrial cultivation that avoids energy-intensive stressors.

## 1. Introduction

Astaxanthin is a high-value red ketocarotenoid widely recognized for its extraordinary antioxidant capacity and diverse biological activities. Numerous studies have demonstrated that its free-radical scavenging ability exceeds that of many common antioxidants, including vitamin E and β-carotene, highlighting its remarkable efficiency in protecting biological systems against oxidative damage (Hussein et al., 2006). Despite this well-established bioactivity, the commercial production of natural astaxanthin still faces significant challenges, particularly in achieving high yields with cost-effective and sustainable cultivation strategies (Aghajani et al., 2026). Because of these potent antioxidant properties, astaxanthin has attracted considerable attention across multiple industrial sectors. It is extensively utilized in nutraceutical products due to its health-promoting effects, in aquaculture as a natural pigmentation agent for salmonids and crustaceans, and increasingly in pharmaceutical and cosmetic formulations owing to its anti-inflammatory, anti-aging, and photoprotective characteristics (Lim et al., 2018; Xie et al., 2025). The growing global demand for natural bioactive compounds has therefore intensified the search for efficient and renewable biological sources of astaxanthin (Aghajani et al., 2026).

Among natural astaxanthin producers, the green microalga *Haematococcus lacustris* (Gir.-Chantr.) Rostaf. (syn. *H. pluvialis* Flot.) is considered one of the most efficient sources of this valuable pigment (Koller et al., 2014). Under favorable conditions, cells remain green, motile, and metabolically active, with resources primarily directed toward photosynthesis and biomass production, resulting in relatively low carotenoid accumulation (Lemoine and Schoefs, 2010). Under environmental stress, however, *H. lacustris* redirects metabolism toward protective secondary metabolites, particularly astaxanthin. Among various stressors, nitrogen and phosphorus limitation are recognized as effective triggers of astaxanthin biosynthesis (Shah et al., 2016; Ariyadasa et al., 2024), as their depletion disrupts normal metabolism and induces profound physiological and biochemical responses.

One of the immediate consequences of nutrient limitation is the disturbance of photosynthetic electron transport and cellular redox homeostasis, which results in the accumulation of reactive oxygen species (ROS). Elevated levels of ROS can cause oxidative damage to lipids, proteins, and nucleic acids if not efficiently neutralized. To cope with this oxidative stress, *H. lacustris* activates a complex antioxidant defense system consisting of both enzymatic and non-enzymatic components. Key antioxidant enzymes, including superoxide dismutase (SOD), catalase (CAT), peroxidase (POD), and ascorbate peroxidase (APX), play essential roles in detoxifying ROS and maintaining intracellular redox balance under stress conditions (Liu et al., 2010). The coordinated activation of these enzymes forms an important protective mechanism that allows cells to survive adverse environmental conditions.

At the same time, oxidative stress functions as a metabolic signal that redirects cellular carbon flux from growth-related pathways toward the synthesis of protective secondary metabolites, particularly carotenoids. Astaxanthin is especially effective in this role due to its strong antioxidant capacity and its ability to quench singlet oxygen and other reactive radicals. Consequently, the accumulation of astaxanthin in stressed cells represents not only a metabolic response but also an adaptive defense mechanism that enhances cellular resistance to oxidative and photic damage (Shah et al., 2016). Moreover, recent molecular studies have demonstrated that the biosynthesis of astaxanthin is tightly linked to the upregulation of key genes in the methylerythritol 4-phosphate (MEP) pathway, including *crtR-b* and *bkt*, which are directly responsive to ROS-mediated signaling (Marcolungo et al., 2024; Hu et al., 2025).

Nutrient stress also induces marked morphological changes in *H. lacustris*. Under favorable conditions, cells are green, motile, and actively dividing, whereas prolonged stress promotes differentiation into non-motile, thick-walled, red aplanospores through massive accumulation of astaxanthin-rich lipid droplets (Boussiba and Vonshak, 1991). These carotenoid-rich droplets protect cellular structures from oxidative and light-induced damage (Ota et al., 2018), while fatty acid esterification enhances astaxanthin stability and bioavailability (Sun et al., 2025). Thus, aplanospore formation represents an integrated survival response to environmental stress.

Despite the considerable commercial importance of natural astaxanthin, developing cultivation strategies that simultaneously achieve high pigment accumulation and satisfactory biomass productivity remains a major challenge in algal biotechnology (Panis and Rosales Carreón, 2016). Moreover, the manipulation of the carbon-to-nitrogen (C/N) ratio has emerged as an effective strategy to redirect metabolic flux toward carotenoid biosynthesis in *H. pluvialis* (Lu et al., 2019). Under nutrient-replete conditions, microalgal cultures typically exhibit rapid growth but relatively low carotenoid accumulation. In contrast, severe nutrient stress may strongly stimulate astaxanthin synthesis but often leads to reduced growth rates and decreased biomass yield. Consequently, identifying cultivation conditions that balance cellular growth with stress-induced pigment production is essential for improving overall productivity in large-scale microalgal systems. To address this challenge, recent studies have turned to systems-level approaches, including transcriptomics and genome-wide co-expression network analyses, which have identified previously unknown gene networks involved in the trade-off between growth and secondary metabolism (Marcolungo et al., 2024; Hu et al., 2025).

In recent years, controlled nutrient-stress strategies have emerged as a promising and cost-effective approach to enhance astaxanthin production in *H. lacustris*. Gradual or graded nutrient limitation may allow cells to experience sufficient metabolic stress to trigger carotenoid biosynthesis while still maintaining acceptable levels of growth and biomass formation. Previous studies have investigated how varying nitrogen and phosphorus availability affects the growth and pigment production of *H. pluvialis*. However, the physiological and biochemical responses to graded nutrient limitation may vary depending on cultivation conditions, the degree of nutrient restriction, and the duration of exposure. Therefore, examining growth performance, antioxidant defense mechanisms, and pigment accumulation across different levels of nutrient limitation under defined cultivation conditions remains valuable for understanding the balance between biomass production and stress-induced pigment accumulation.

Given the interplay among nutrient availability, oxidative stress, pigment metabolism, and morphological changes, understanding these processes is essential for optimizing astaxanthin production. This study therefore aimed to determine how graded nutrient limitation affects the physiological and biochemical responses of *H. lacustris*, using Bold’s Basal Medium (BBM) diluted to 1/2, 1/3, 1/4, and 1/5 of its standard nitrogen and phosphorus concentrations. Specifically, we set out (i) to quantify growth, pigment composition, antioxidant enzyme activities, and cellular morphology across this dilution gradient, and (ii) to identify the stress level that maximizes astaxanthin accumulation while minimizing adverse effects on photosynthetic capacity and biomass production. The findings provide insights into the physiological and biochemical responses associated with nutrient stress-induced astaxanthin accumulation and may contribute to the development of more efficient strategies for natural astaxanthin production.

## 2. Material and methods

### 2.1. Algal strain and culture conditions

The initial stock culture of *Haematococcus lacustris* (Gir.-Chantr.) Rostaf. was obtained from the Microorganisms Bank of the National Center for Genetic and Biological Resources of Iran (strain No. 50084). The nomenclature used here follows Nakada and Ota (2016), who treat *H. pluvialis* Flot. as a synonym of *H. lacustris*. Prior to the experiment, the strain was maintained in BBM, prepared according to the composition given by Bischoff and Bold (1963), to ensure physiological stability and uniformity of the inoculum. Stock cultures were grown at 25 ± 1 °C under continuous aeration and illuminated with a mixture of cool-white and warm-white light-emitting diode (LED) lamps providing approximately 100 µmol photons m^-2^ s^-1^ of photosynthetically active radiation (400–700 nm). A 16:8 h light–dark photoperiod was applied to maintain vegetative growth during the pre-culture phase. Cells used for inoculation were harvested from exponentially growing cultures to ensure comparable physiological status across treatments (Andersen, 2005; Borowitzka and Moheimani, 2013).

### 2.2. Experimental design and nutrient stress treatments

To evaluate the effects of nutrient limitation on the physiological and biochemical responses of *H. lacustris*, a graded nutrient-stress design was employed. Five media were prepared based on BBM containing different concentrations of nitrogen and phosphorus: full-strength BBM (control), and 1/2, 1/3, 1/4, and 1/5 of the standard nitrogen and phosphorus concentrations, while all other medium components were maintained at standard BBM concentrations. This approach generated a controlled nutrient gradient rather than abrupt nutrient deprivation.

Experiments were conducted in 250 mL sterile Erlenmeyer flasks containing 150 mL of culture medium. Each flask was inoculated with exponentially growing cells to an initial optical density at 720 nm (OD_720_) of approximately 0.10. This wavelength was selected to minimize interference from photosynthetic pigments. Cultures were maintained under the same temperature, light, and aeration conditions described in Section 2.1. Nutrient-stress induction through nitrogen and phosphorus limitation is widely recognized as an effective strategy for stimulating carotenoid accumulation in *Haematococcus* species (Boussiba and Vonshak, 1991; Shah et al., 2016). Each treatment consisted of four independent biological replicates, each replicate being a separately inoculated flask, resulting in a total of 20 experimental cultures. The cultivation period lasted 14 days, and sampling was performed on days 3, 7, and 14, representing early stress response, intermediate physiological adjustment, and late-stage stress adaptation associated with carotenoid accumulation. Cell counts were taken every two days.

### 2.3. Biomass determination

Biomass concentration was estimated using two complementary methods: optical density measurement and dry weight determination. Optical density was recorded at OD_720_ using a ultraviolet–visible (UV–Vis) spectrophotometer with sterile BBM as the blank, a measure commonly used for estimating algal biomass (Andersen, 2005).

For dry weight (DW) determination, 10 mL of culture was filtered through pre-weighed Whatman GF/C glass fiber filters. The filters were dried at 70 °C until constant weight and reweighed. Biomass concentration was calculated as g DW mL^-1^ of culture. A calibration curve relating OD_720_ to DW was established using measurements obtained at days 3, 7, and 14, allowing OD values to be converted into biomass estimates for all replicates.

### 2.4. Pigment extraction and quantification

Photosynthetic pigments were extracted using 90% (v/v) acetone following standard spectrophotometric procedures for algal pigment analysis (Lichtenthaler, 1987). Approximately 5 mL of culture was centrifuged, and the pellet was resuspended in acetone, vortexed thoroughly, and incubated at 4 °C in darkness for 24 h to ensure complete pigment extraction. After centrifugation at 5000 × g for 10 min, the absorbance of the supernatant was measured at 470, 645, and 663 nm using a UV–Vis spectrophotometer. Concentrations of chlorophyll *a*, chlorophyll *b*, and total carotenoids were calculated using the standard equations described by Lichtenthaler (1987) and are expressed on a fresh weight (FW) basis.

Astaxanthin extraction was performed according to the method described by Boussiba and Vonshak (1991) with minor modifications. Harvested cells were subjected to repeated freeze–thaw cycles in dimethyl sulfoxide (DMSO) to facilitate cell disruption. Samples were incubated at 70 °C until complete pigment extraction occurred. The absorbance of the extract was recorded at 492 nm, and astaxanthin concentration was calculated using the extinction coefficient for DMSO extracts as described in previous studies (Boussiba and Vonshak, 1991; Shah et al., 2016).

### 2.5. Determination of total phenolics and flavonoids

Total phenolic content (TPC) was determined using the Folin–Ciocalteu colorimetric method as described by Singleton and Rossi (1965), with gallic acid used as the calibration standard. Absorbance was measured at 765 nm, and results were expressed as mg gallic acid equivalents (GAE) g^-1^ fresh weight.

Total flavonoid content was quantified using the aluminum chloride (AlCl_3_) colorimetric assay, following the procedure reported by Chang et al. (2002). Absorbance was measured at 510 nm, and results were expressed as mg quercetin equivalents (QE) g^-1^ fresh weight.

### 2.6. Determination of total soluble protein

Total soluble protein content was determined using the Bradford assay with bovine serum albumin (BSA) as the calibration standard (Bradford, 1976). Absorbance was recorded at 595 nm.

### 2.7. Antioxidant enzyme assays

For enzyme analysis, algal pellets were homogenized in ice-cold phosphate buffer (50 mM, pH 7.0) containing 1% (w/v) polyvinylpolypyrrolidone (PVPP) to remove phenolic interference. The homogenate was centrifuged at 12,000 × g for 20 min at 4 °C, and the resulting supernatant was used for enzyme assays.

SOD activity was determined according to the method of Beauchamp and Fridovich (1971), based on the inhibition of nitroblue tetrazolium (NBT) photoreduction. CAT activity was measured following the method of Aebi (1984) by monitoring the decrease in absorbance at 240 nm due to the decomposition of hydrogen peroxide (H_2_O_2_). POD activity was determined using the guaiacol oxidation method described by Chance and Maehly (1955), with absorbance recorded at 470 nm. APX activity was determined according to Nakano and Asada (1981) by monitoring the ascorbate-dependent reduction of H_2_O_2_ at 290 nm. Enzyme activities were normalized to total soluble protein content and are expressed as U mg^-1^ protein.

### 2.8. Statistical analysis

All experiments were performed using four independent biological replicates (*n* = 4); each replicate was a separately inoculated flask, and a single sample was drawn from each flask at each sampling time, so that n refers to biological and not technical replicates. The complete experiment was repeated four times in the laboratory, with comparable results. Before analysis, data were checked for normality using the one-way ANOVA test and for homogeneity of variance using Duncan’s test. Data were then analyzed using two-way analysis of variance (ANOVA), with nutrient treatment and cultivation time as fixed factors. All tests were two-sided, and no adjustment for multiple comparisons was applied beyond the post-hoc procedure itself. When significant differences were detected, Duncan’s multiple range test was used for post-hoc comparison of means. Statistical significance was accepted at *p* < 0.05. Results are presented as arithmetic mean ± standard deviation (SD) of four independent biological replicates. Statistical analyses were performed using SPSS v.26 (IBM Corp., Armonk, NY, USA), and graphs were prepared using Microsoft Excel (Microsoft Corp., Redmond, WA, USA).

## 3. Results

### 3.1. Cell density response of *H. lacustris* to nutrient dilution

The population dynamics of *H. lacustris* cultured under graded nutrient dilution exhibited distinct growth patterns over the 14-day experimental period (Fig. 1). During the initial phase (days 0–4), all treatments displayed a typical lag phase, characterized by minimal increases in cell density, with values generally remaining below 40 cells mL^-1^. No treatments differed significantly on day 0 (*p* > 0.05). On day 2, cell density differed significantly, with the 1/3 and 1/5 BBM treatments showing higher densities than the control. However, the 1/3 BBM treatment remained statistically comparable to the control on days 6 and 8.

**Fig. 1.**
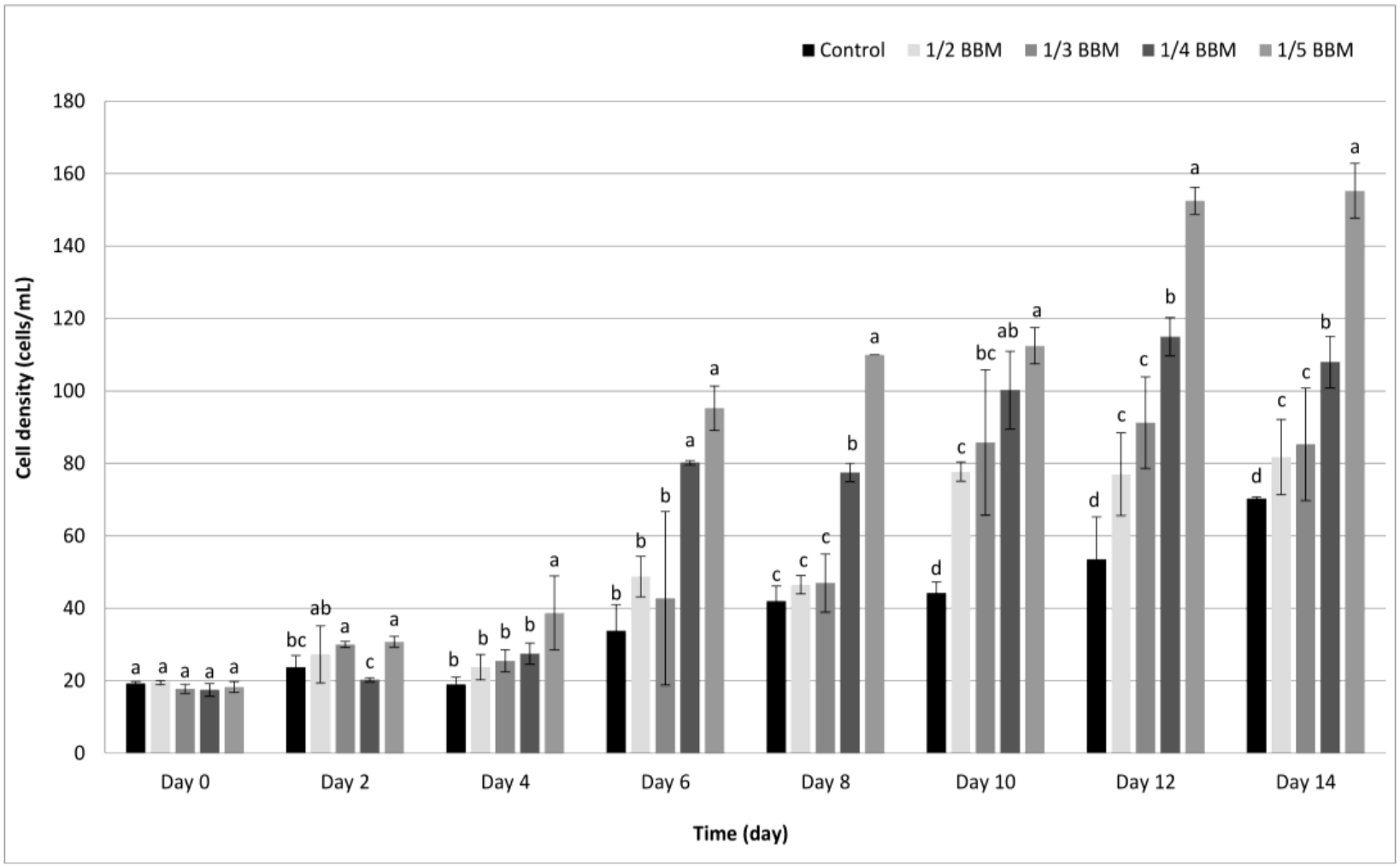
Cell density dynamics of *H. lacustris* under graded nutrient dilution over the 14-day cultivation period. Treatments were full-strength BBM (control) and BBM diluted to 1/2, 1/3, 1/4, and 1/5 of its standard nitrogen and phosphorus concentration. Values are means ± standard deviation (SD) of four independent biological replicates (*n* = 4). Different lowercase letters indicate significant differences among treatments within each sampling day according to Duncan’s multiple range test (*p* < 0.05). BBM, Bold’s Basal Medium.

From day 6 onward, a clear divergence in growth responses emerged. Cultures grown under the most severe nutrient limitation (1/5 BBM) showed a pronounced increase in cell density, reaching ≈95.25 cells mL^-1^ by day 6, which was significantly higher than the control (≈33.75 cells mL^-1^). Similarly, the 1/4 BBM treatment demonstrated enhanced growth, achieving ≈80.25 cells mL^-1^, whereas the 1/2 and 1/3 BBM treatments exhibited moderate growth rates. While they remained statistically comparable to the control during the early stress phase (days 6 and 8), they showed significantly higher cell densities than the control from day 10 onward.

By day 12, the 1/5 BBM treatment had reached ≈152.5 cells mL^-1^, representing nearly a threefold increase compared with the control (≈53.5 cells mL^-1^). The 1/4 BBM treatment also maintained relatively high cell densities (≈115 cells mL^-1^) and significantly exceeded the control group. By day 14, cell densities in the highly diluted treatments had plateaued but remained significantly higher than those observed in the control, with the 1/5 BBM treatment showing approximately a 2.2-fold increase compared with the control (155 vs. 70 cells mL^-1^).

Overall, the results indicate that strong nutrient dilution, particularly in the 1/5 BBM treatment, markedly enhanced cell proliferation of *H. lacustris*, leading to the highest cell density among the tested conditions.

### 3.2. Pigment composition and metabolic reorientation

The physiological adjustment of *H. lacustris* to nutrient deprivation was assessed by tracking temporal changes in its primary photosynthetic pigments (chlorophylls a and b) and secondary metabolites (total carotenoids). Pigment composition changed markedly over the cultivation period (Figs. 2a, 2b and 3).

**Fig. 2a.2b.**
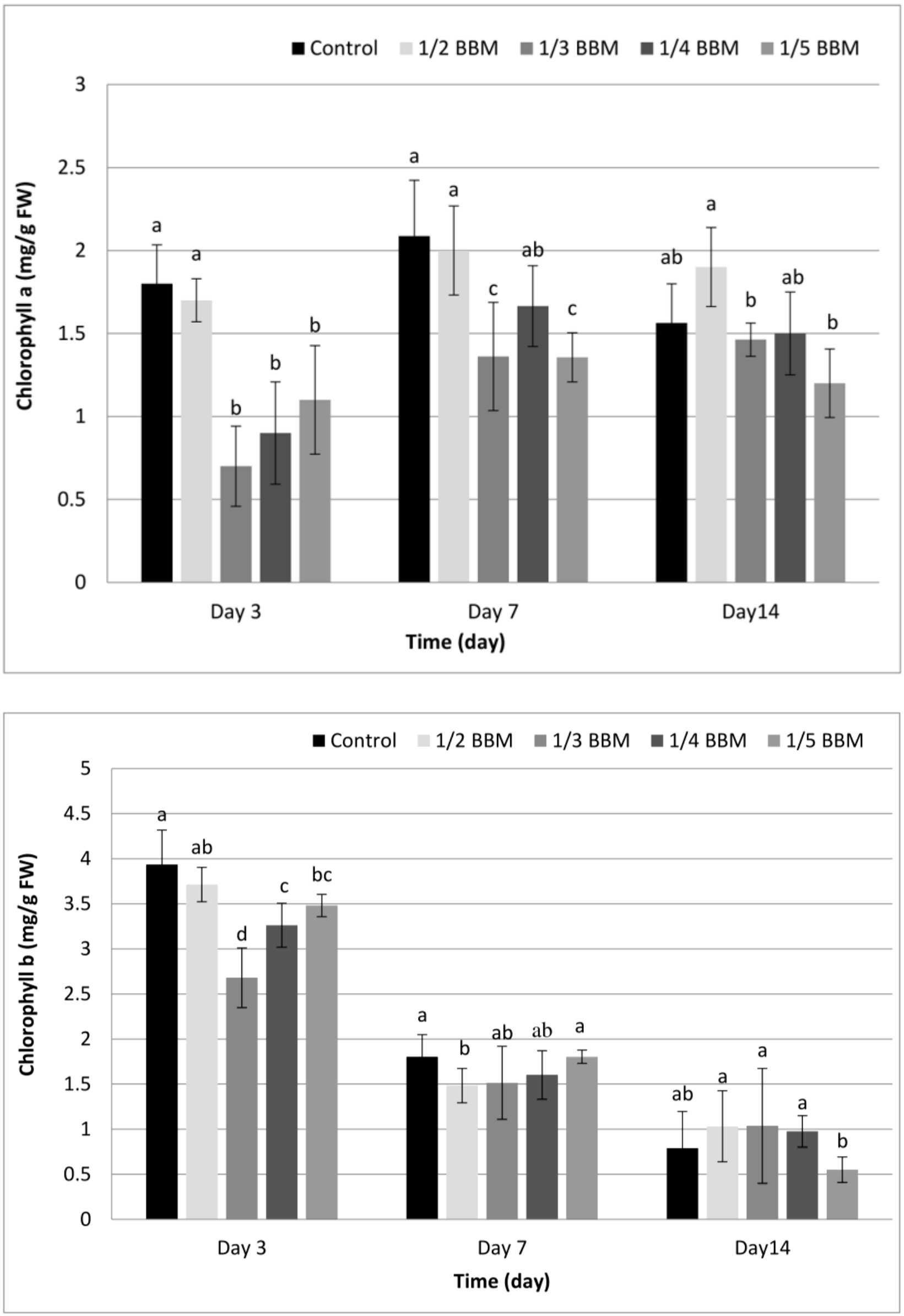
Chlorophyll content in *H. lacustris* under graded nutrient dilution. (a) Chlorophyll *a* content and (b) chlorophyll *b* content (mg g^-1^ FW) measured at 3, 7, and 14 days of cultivation. Treatments were control, 1/2 BBM, 1/3 BBM, 1/4 BBM, and 1/5 BBM. Values are means ± standard deviation (SD) of four independent biological replicates (*n* = 4). Different lowercase letters indicate significant differences among treatments within each sampling day according to Duncan’s multiple range test (*p* < 0.05). FW, fresh weight. BBM, Bold’s Basal Medium.

**Fig. 3.**
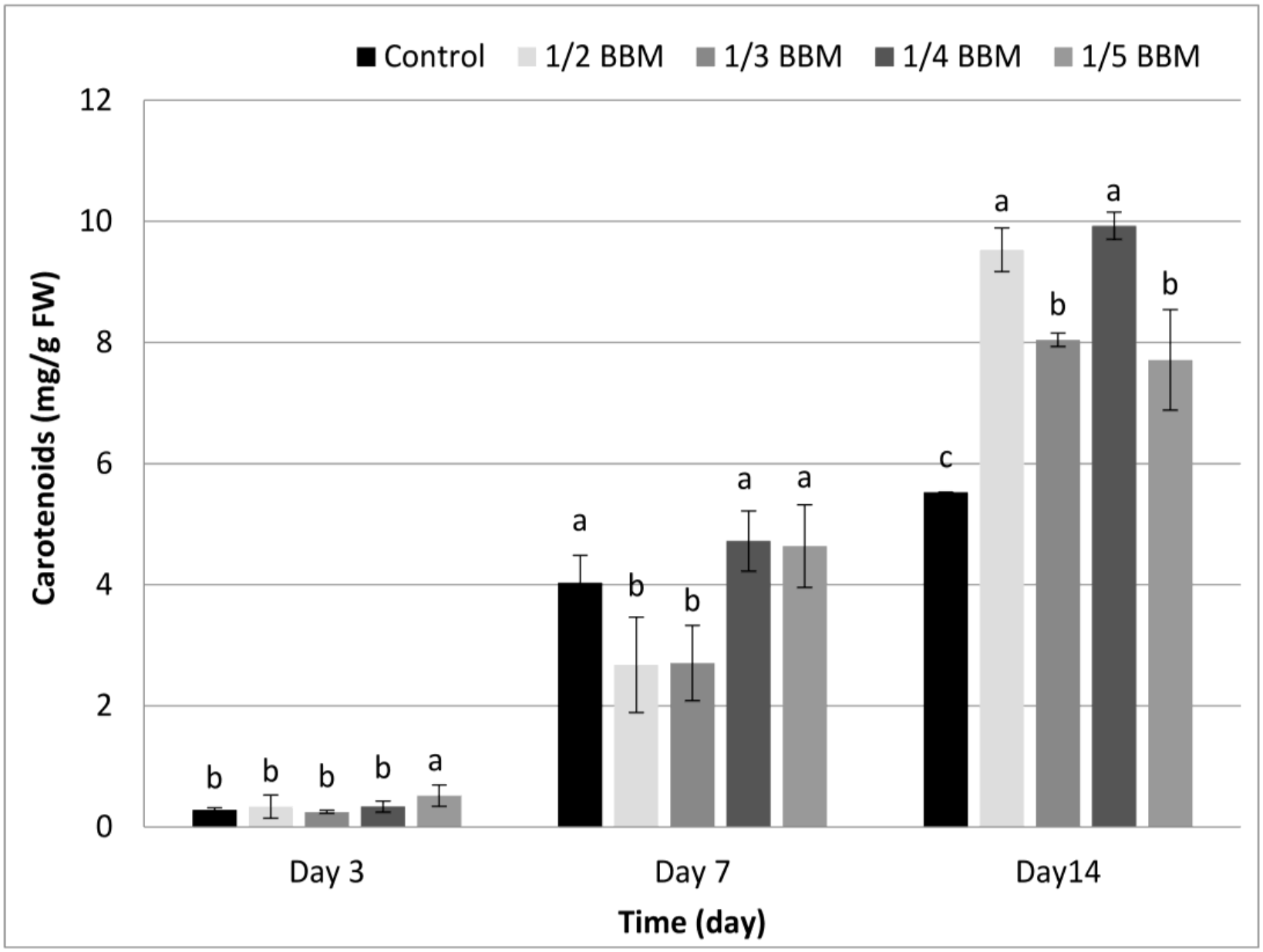
Total carotenoid content (mg g^-1^ FW) in *H. lacustris* under graded nutrient dilution over the 14-day cultivation period. Values are means ± standard deviation (SD) of four independent biological replicates (*n* = 4). Different lowercase letters indicate significant differences among treatments within each sampling day according to Duncan’s multiple range test (*p* < 0.05). FW, fresh weight. Treatments were full-strength BBM (control) and 1/2, 1/3, 1/4, and 1/5 of the standard nitrogen and phosphorus concentrations; other medium components were unchanged.

Chlorophyll *a* content exhibited a treatment-dependent pattern over time (Fig. 2a). On day 3, the control and 1/2 BBM treatments showed significantly higher chlorophyll *a* levels (≈1.8 and 1.7 mg g^-1^ FW, respectively) compared with the 1/3, 1/4, and 1/5 BBM treatments (0.7, 0.9, and 1.1 mg g^-1^ FW, respectively). By day 7, chlorophyll *a* levels increased across most treatments, with the control reaching the highest value (2.09 mg g^-1^ FW), while the 1/5 BBM treatment showed the lowest (1.36 mg g^-1^ FW). By day 14, chlorophyll *a* levels partially recovered in stressed treatments, with the 1/2 BBM treatment reaching 1.9 mg g^-1^ FW, which was statistically comparable to the control (1.56 mg g^-1^ FW), while the 1/3, 1/4, and 1/5 BBM treatments remained at lower levels (1.46, 1.50, and 1.20 mg g^-1^ FW, respectively).

In contrast, chlorophyll *b* content showed a marked decline across all treatments during the cultivation period (Fig. 2b). On day 3, chlorophyll *b* levels ranged from 2.68 to 3.94 mg g^-1^ FW, with the control (3.94 mg g^-1^ FW), 1/2 BBM (3.71 mg g^-1^ FW), and 1/5 BBM (3.48 mg g^-1^ FW) treatments showing the highest values. By day 7, chlorophyll *b* levels dropped by 49% in all treatments, ranging from 1.36 to 1.80 mg g^-1^ FW, with no significant differences among most treatments. By day 14, chlorophyll *b* remained low (0.55–1.03 mg g^-1^ FW), although the 1/2, 1/3, and 1/4 BBM treatments showed slightly higher levels than the 1/5 BBM treatment.

The trajectory of total carotenoids showed a clear increase under nutrient stress (Fig. 3). Carotenoid levels remained relatively low during the early phase but rose sharply in the later stages of cultivation. By day 14, all nutrient-limited treatments showed significantly higher carotenoid accumulation than the control. Among all treatments, the 1/4 BBM treatment reached the highest value, at approximately 9.9 mg g^-1^ FW, followed closely by the 1/2 BBM treatment (9.5 mg g^-1^ FW). The 1/3 and 1/5 BBM treatments also showed substantial increases (8.0 and 7.7 mg g^-1^ FW, respectively), while the control group remained the lowest.

Across the cultivation period, chlorophyll *b* showed a decreasing trend, whereas total carotenoids increased in the nutrient-limited treatments. The progressive color shift from green to red, reflecting the decline in chlorophylls and the rise in carotenoids, is shown in Fig. 4.

**Fig. 4.**
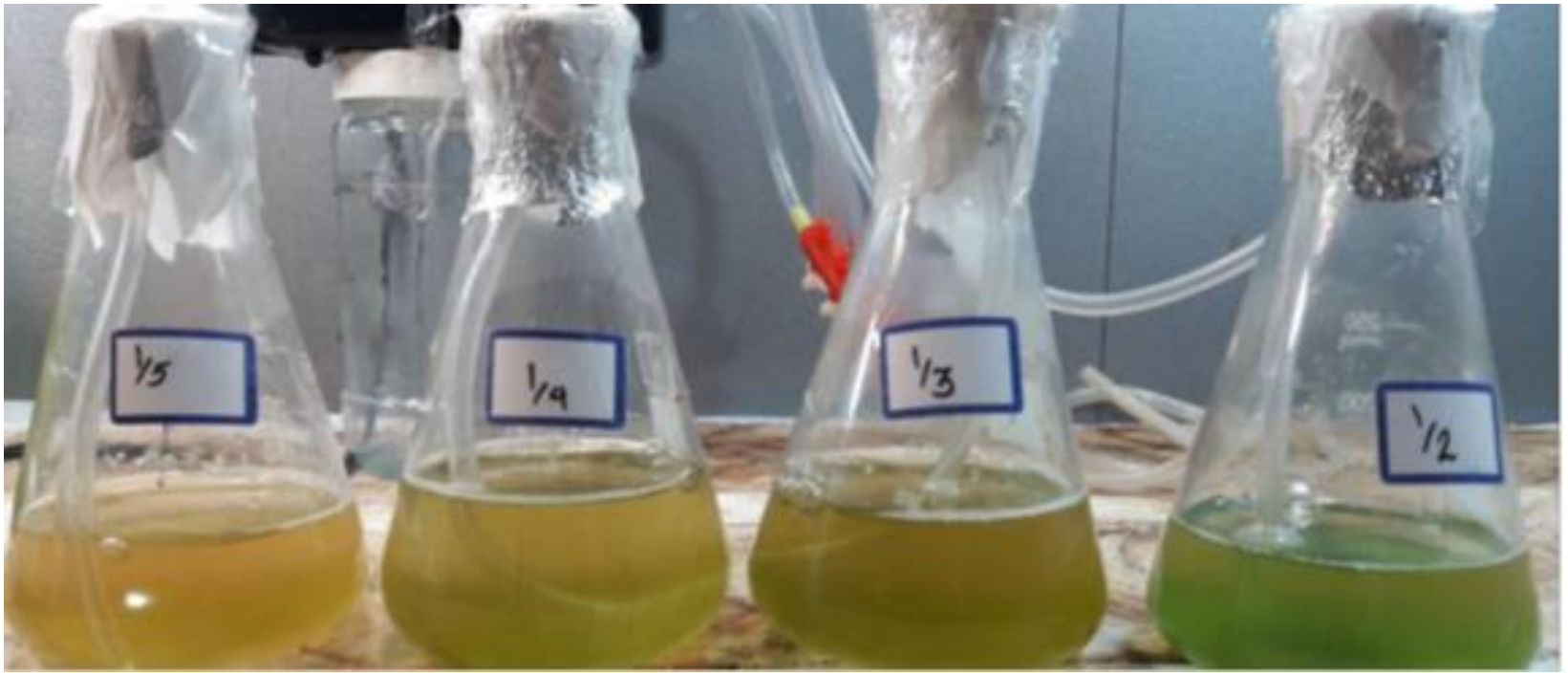
Color variation of *H. lacustris* cultures under graded nutrient-stress treatments. From left to right: 1/5, 1/4, 1/3, and 1/2 BBM. The photograph shows differences in culture color among the nutrient treatments. BBM, Bold’s Basal Medium.

### 3.3. Total phenolic and flavonoid content under nutritional stress

The temporal changes in TPC of *H. lacustris* under graded nutrient limitation are presented in Fig. 5. On day 3, TPC was highest in the control group (6.24 mg GAE g^-1^ FW) and lowest in the 1/5 BBM treatment (3.68 mg GAE g^-1^ FW), with values decreasing progressively with increasing stress intensity. By day 7, TPC increased across all treatments, with the control maintaining the highest level (7.48 mg GAE g^-1^ FW), followed by the 1/2 BBM treatment (6.51 mg GAE g^-1^ FW). The 1/3, 1/4, and 1/5 BBM treatments showed similar TPC levels (4.61–5.03 mg GAE g^-1^ FW), which were significantly lower than the control. By day 14, the differences among treatments became smaller, although the control (5.22 mg GAE g^-1^ FW) and 1/3 BBM (4.60 mg GAE g^-1^ FW) still maintained relatively higher values.

**Fig. 5.**
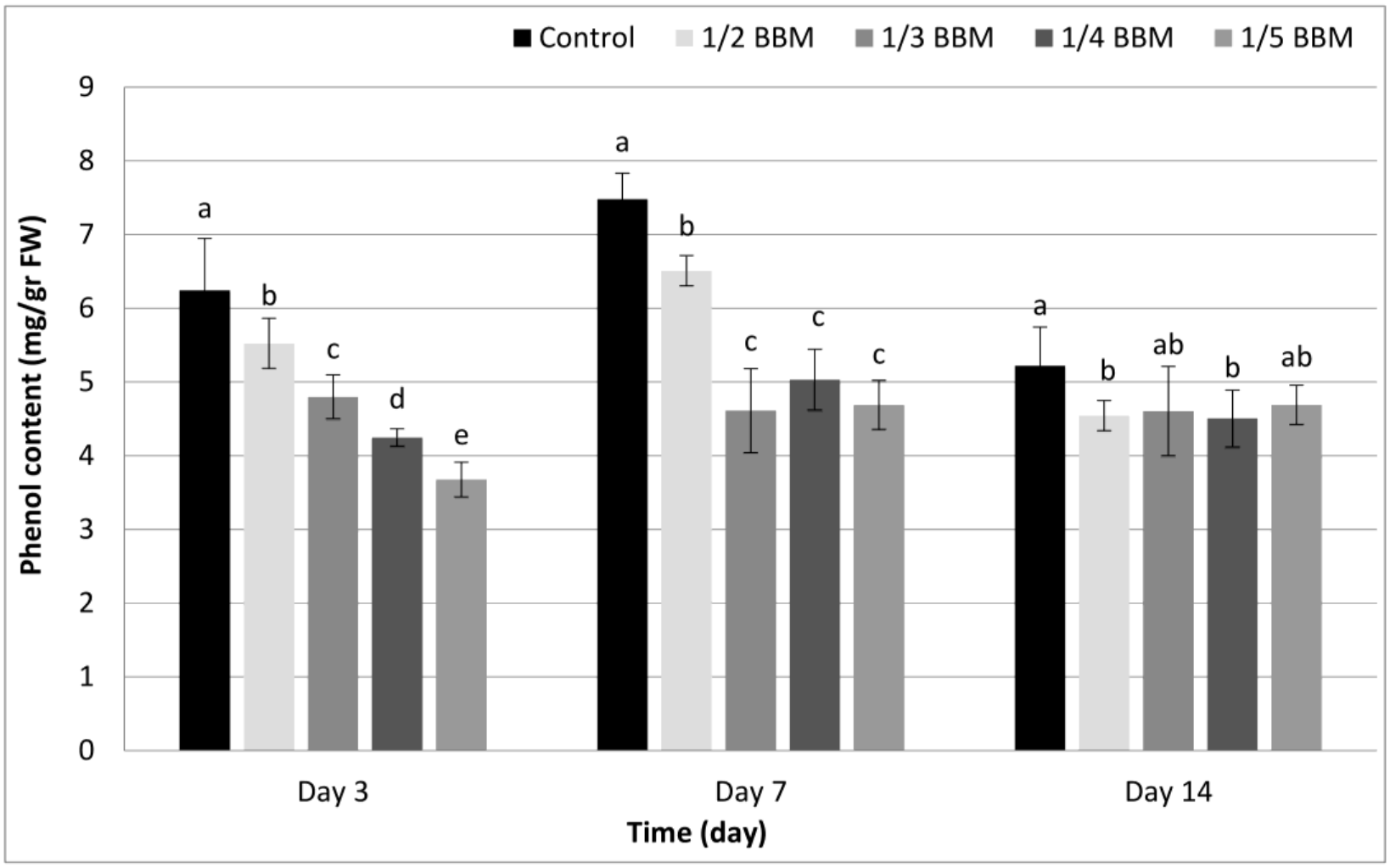
Total phenolic content (mg GAE g^-1^ FW) in *H. lacustris* under graded nutrient dilution over the 14-day cultivation period. GAE, gallic acid equivalents. Values are means ± standard deviation (SD) of four independent biological replicates (*n* = 4). Different lowercase letters indicate significant differences among treatments within each sampling day according to Duncan’s multiple range test (*p* < 0.05). FW, fresh weight. Treatments were full-strength BBM (control) and 1/2, 1/3, 1/4, and 1/5 of the standard nitrogen and phosphorus concentrations; other medium components were unchanged.

Flavonoid accumulation exhibited a pattern generally similar to TPC, with some notable differences (Fig. 6). On day 3, the control group showed the highest flavonoid content (23.12 mg QE g^-1^ FW), while the 1/5 BBM treatment showed the lowest (15.49 mg QE g^-1^ FW), with a clear gradient across treatments. By day 7, flavonoid content increased in all treatments, with the control (25.82 mg QE g^-1^ FW) significantly surpassing the other treatments. The 1/2 BBM treatment (21.46 mg QE g^-1^ FW) occupied an intermediate position, while the 1/3, 1/4, and 1/5 BBM treatments showed the lowest values (17.46–19.69 mg QE g^-1^ FW). By day 14, the control declined to 17.12 mg QE g^-1^ FW, while the 1/2 BBM treatment (19.94 mg QE g^-1^ FW) retained the highest flavonoid content among the stressed cultures, with the 1/3 BBM treatment showing the lowest value (13.96 mg QE g^-1^ FW).

**Fig. 6.**
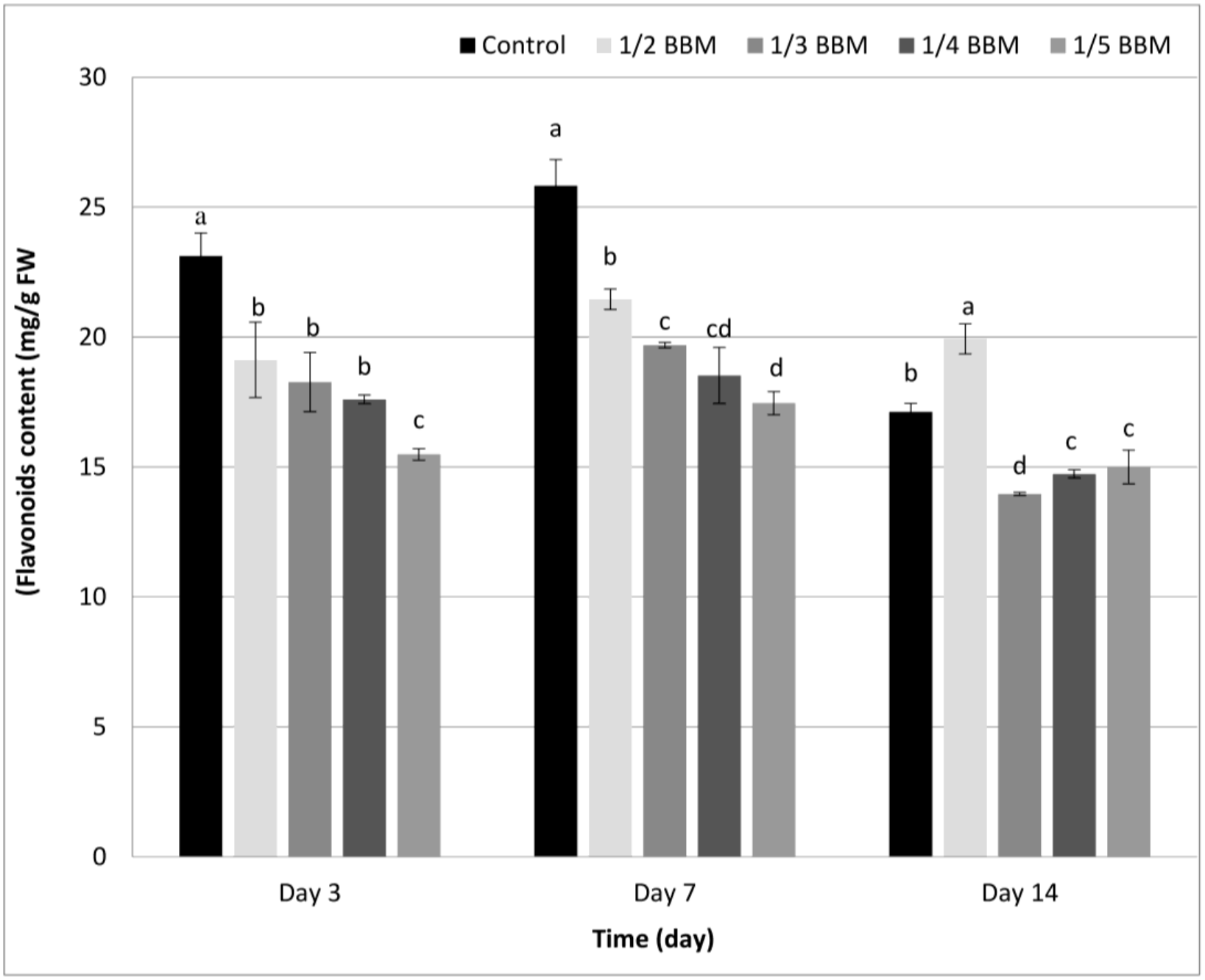
Total flavonoid content (mg QE g^-1^ FW) in *H. lacustris* under graded nutrient dilution over the 14-day cultivation period. QE, quercetin equivalents. Values are means ± standard deviation (SD) of four independent biological replicates (*n* = 4). Different lowercase letters indicate significant differences among treatments within each sampling day according to Duncan’s multiple range test (*p* < 0.05). FW, fresh weight. Treatments were full-strength BBM (control) and 1/2, 1/3, 1/4, and 1/5 of the standard nitrogen and phosphorus concentrations; other medium components were unchanged.

Across the cultivation period, TPC and flavonoid content showed similar temporal trends, with higher values in the control during the early and mid-phases and smaller differences among treatments at day 14.

### 3.4. Enzymatic antioxidant responses

#### 3.4.1. Catalase activity under nutritional stress

The catalytic activity of CAT was monitored to assess the cellular enzymatic response to nutritional stress (Fig. 7). On day 3, the 1/4 and 1/5 BBM treatments (3.50 and 2.81 U mg^-1^ protein, respectively) showed significantly higher CAT activity than the other treatments. By day 7, CAT activity increased further in the 1/4 BBM treatment and remained elevated in the 1/5 BBM treatment (4.08 and 2.55 U mg^-1^ protein, respectively), so these two treatments still showed the highest activities among all groups. The 1/2 and 1/3 BBM treatments exhibited moderate activities (1.97 and 1.92 U mg^-1^ protein), while the control remained at the lowest level (1.34 U mg^-1^ protein). By day 14, CAT activity decreased in all treatments except the control. The 1/2 BBM treatment showed the lowest activity (0.60 U mg^-1^ protein), while the 1/5 BBM treatment maintained relatively stable activity (1.60 U mg^-1^ protein) compared with the control (1.55 U mg^-1^ protein).

**Fig. 7.**
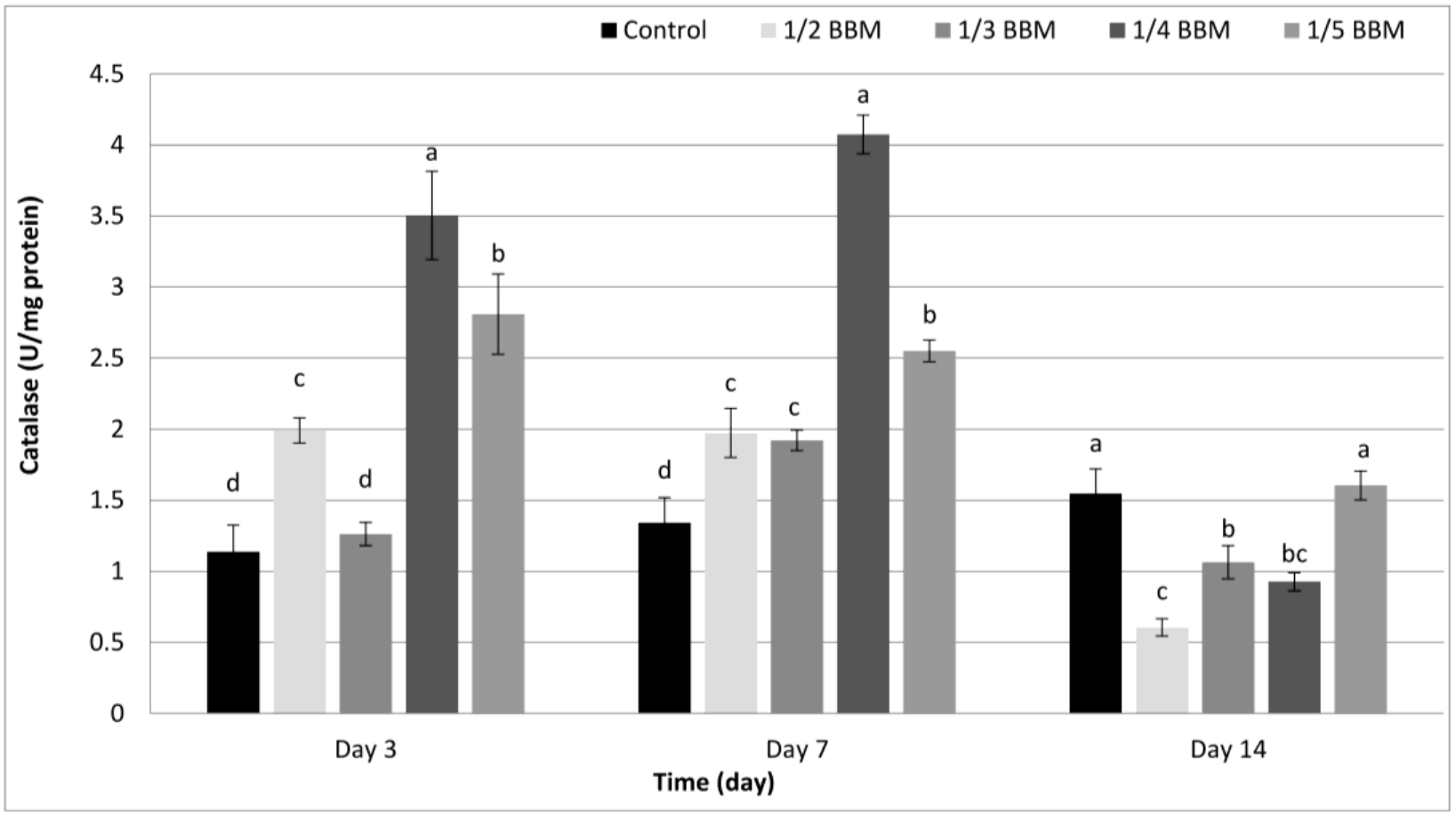
Catalase (CAT) activity (U mg^-1^ protein) in *H. lacustris* under graded nutrient dilution over the 14-day cultivation period. Values are means ± standard deviation (SD) of four independent biological replicates (*n* = 4). Different lowercase letters indicate significant differences among treatments within each sampling day according to Duncan’s multiple range test (*p* < 0.05). Treatments were full-strength BBM (control) and 1/2, 1/3, 1/4, and 1/5 of the standard nitrogen and phosphorus concentrations; other medium components were unchanged.

#### 3.4.2. Ascorbate peroxidase activity under nutritional stress

APX activity exhibited a strong treatment-dependent pattern during cultivation (Fig. 8). On day 3, APX activity increased progressively with stress intensity, with the 1/5 BBM treatment showing the highest activity (81.69 U mg^-1^ protein), followed by the 1/4 BBM treatment (13.72 U mg^-1^ protein). The 1/2 and 1/3 BBM treatments showed moderate activities (6.71 and 6.12 U mg^-1^ protein), while the control exhibited the lowest activity (2.38 U mg^-1^ protein). By day 7, APX activity in the 1/5 BBM treatment reached its maximum (138.44 U mg^-1^ protein), which was substantially higher than in all other treatments. The 1/4 BBM treatment also showed elevated activity (17.36 U mg^-1^ protein), while the 1/2, 1/3, and control treatments remained at low levels (7.41, 7.37, and 2.90 U mg^-1^ protein, respectively). By day 14, APX activity declined in all nutrient-limited treatments, whereas it increased in the control. The control (10.52 U mg^-1^ protein) and the 1/5 BBM treatment (6.68 U mg^-1^ protein) showed the highest activities, while the 1/4 BBM treatment showed the lowest (4.24 U mg^-1^ protein).

**Fig. 8.**
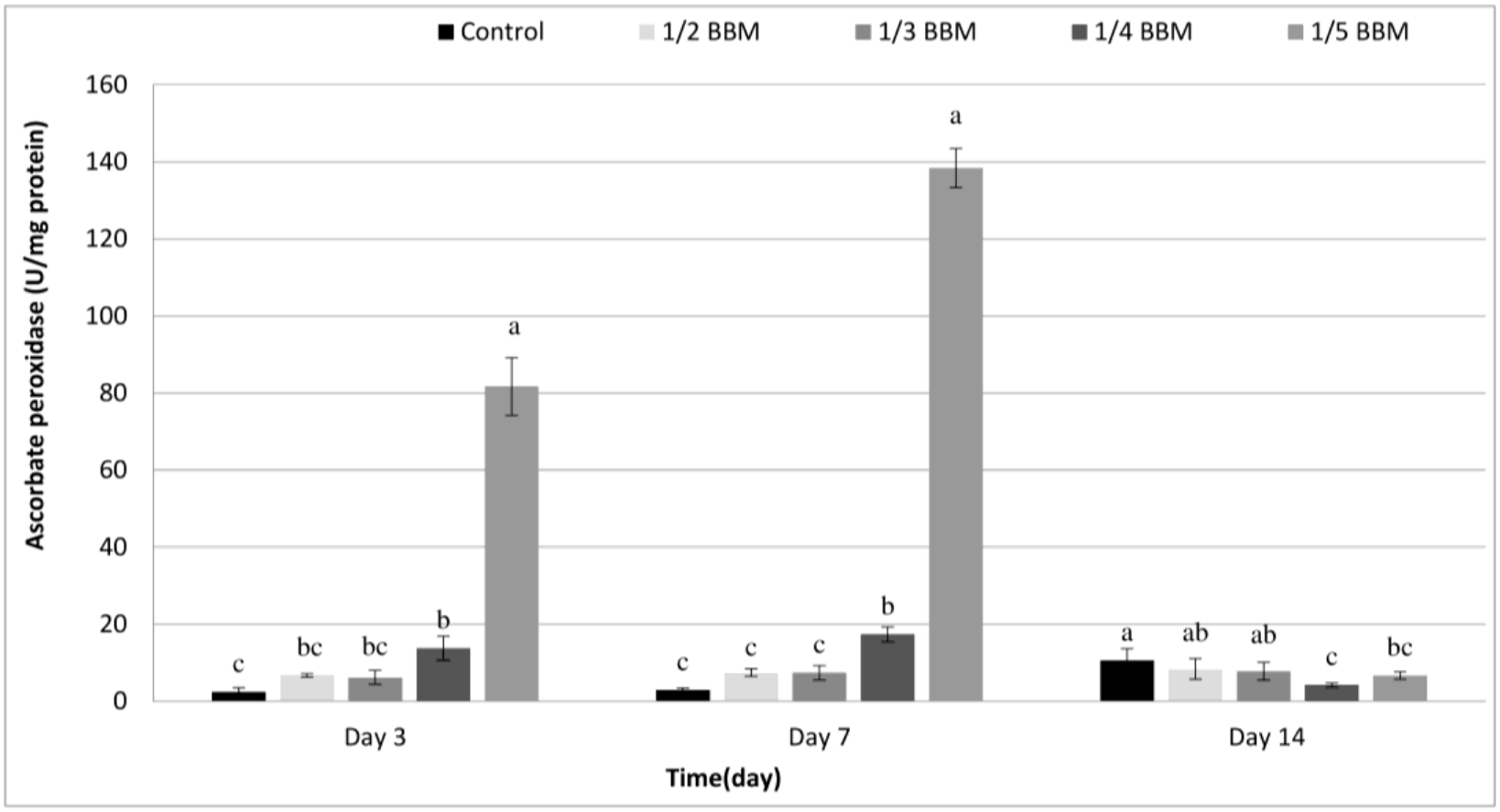
Ascorbate peroxidase (APX) activity (U mg^-1^ protein) in *H. lacustris* under graded nutrient dilution over the 14-day cultivation period. Values are means ± standard deviation (SD) of four independent biological replicates (*n* = 4). Different lowercase letters indicate significant differences among treatments within each sampling day according to Duncan’s multiple range test (*p* < 0.05). Treatments were full-strength BBM (control) and 1/2, 1/3, 1/4, and 1/5 of the standard nitrogen and phosphorus concentrations; other medium components were unchanged.

#### 3.4.3. Peroxidase activity under nutritional stress

The profile of POD activity was similarly dependent on stress dosage and cultivation stage (Fig. 9). On day 3, the 1/5 and 1/4 BBM treatments (0.24 and 0.25 U mg^-1^ protein, respectively) exhibited significantly higher POD activity than the other treatments. By day 7, POD activity peaked in all nutrient-limited treatments except 1/3 BBM, with the 1/4 and 1/5 BBM treatments showing the highest activities (0.27 and 0.26 U mg^-1^ protein, respectively), followed by the 1/2 BBM treatment (0.214 U mg^-1^ protein). The 1/3 BBM treatment showed moderate activity (0.16 U mg^-1^ protein), while the control remained at the lowest level (0.09 U mg^-1^ protein). By day 14, a distinct pattern emerged: the 1/3 BBM treatment showed the highest POD activity (0.16 U mg^-1^ protein), followed by the 1/5 BBM treatment (0.15 U mg^-1^ protein), while the 1/2 BBM treatment maintained moderate activity (0.13 U mg^-1^ protein). The control and 1/4 BBM treatments showed the lowest activities (0.12 and 0.10 U mg^-1^ protein, respectively).

**Fig. 9.**
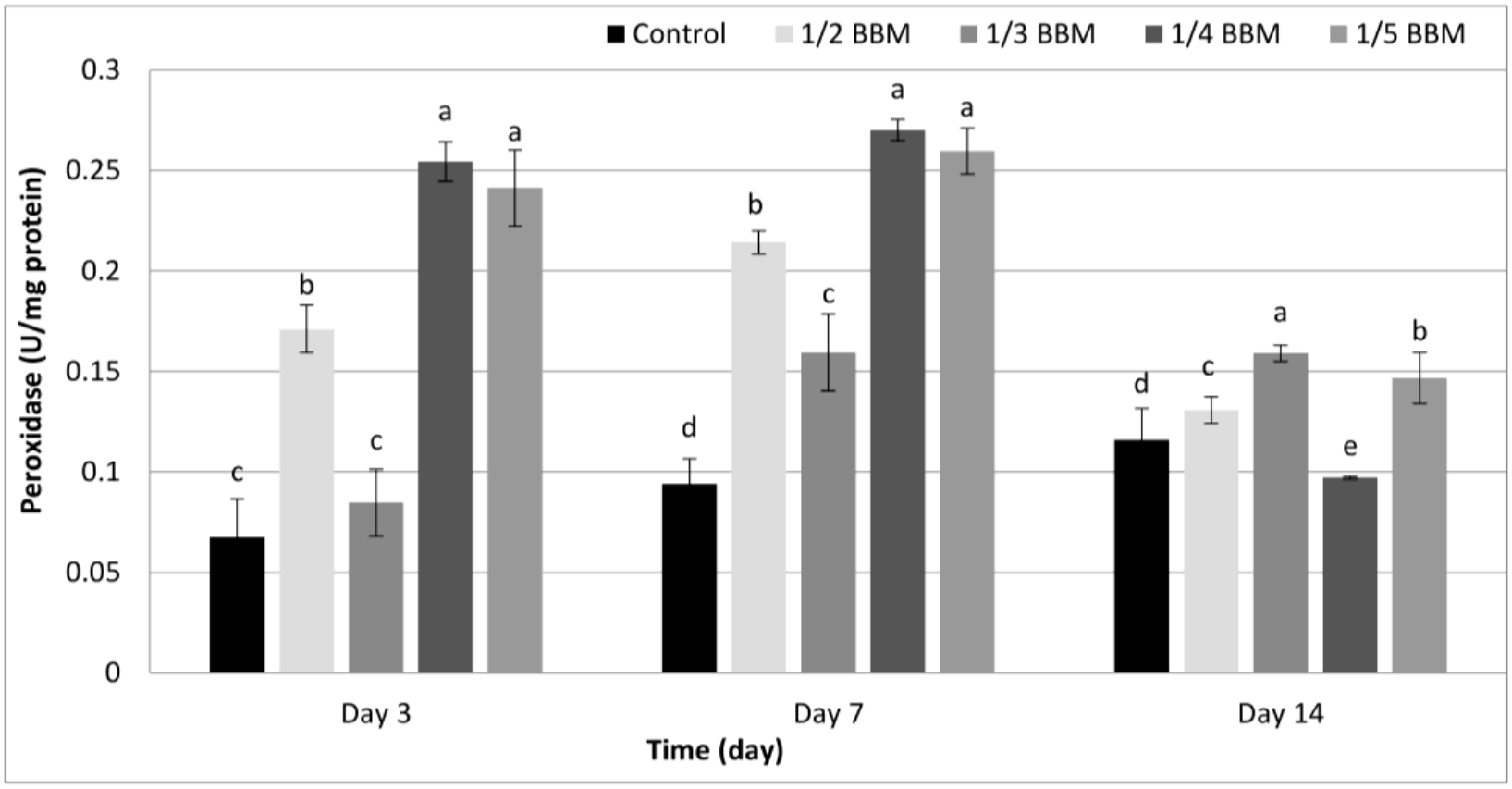
Peroxidase (POD) activity (U mg^-1^ protein) in *H. lacustris* under graded nutrient dilution over the 14-day cultivation period. Values are means ± standard deviation (SD) of four independent biological replicates (*n* = 4). Different lowercase letters indicate significant differences among treatments within each sampling day according to Duncan’s multiple range test (*p* < 0.05). Treatments were full-strength BBM (control) and 1/2, 1/3, 1/4, and 1/5 of the standard nitrogen and phosphorus concentrations; other medium components were unchanged.

#### 3.4.4. Superoxide dismutase activity under nutritional stress

SOD activity increased with the severity of nutritional limitation (Fig. 10). On day 3, the 1/5 BBM treatment (558.27 U mg^-1^ protein) showed the highest SOD activity, followed by the 1/4 BBM treatment (468.45 U mg^-1^ protein). The 1/2 BBM treatment (397.19 U mg^-1^ protein) showed moderate activity, while the control and 1/3 BBM treatments exhibited the lowest activities (193.78 and 192.82 U mg^-1^ protein, respectively). By day 7, SOD activity reached its maximum in the 1/2, 1/4, and 1/5 BBM treatments, with the 1/5 BBM treatment showing the highest activity (674.04 U mg^-1^ protein), followed by the 1/4 BBM treatment (634.05 U mg^-1^ protein). The 1/2, 1/3, and control treatments showed substantially lower activities (531.99, 295.79, and 260.49 U mg^-1^ protein, respectively). By day 14, SOD activity showed a different pattern, with activity in the control and the 1/3 BBM treatment having continued to rise: the 1/5 BBM treatment maintained the highest activity (395.61 U mg^-1^ protein), followed by the 1/3 BBM treatment (361.58 U mg^-1^ protein). The control also showed relatively high activity (325.59 U mg^-1^ protein), while the 1/4 and 1/2 BBM treatments showed the lowest activities (212.30 and 196.94 U mg^-1^ protein, respectively).

**Fig. 10.**
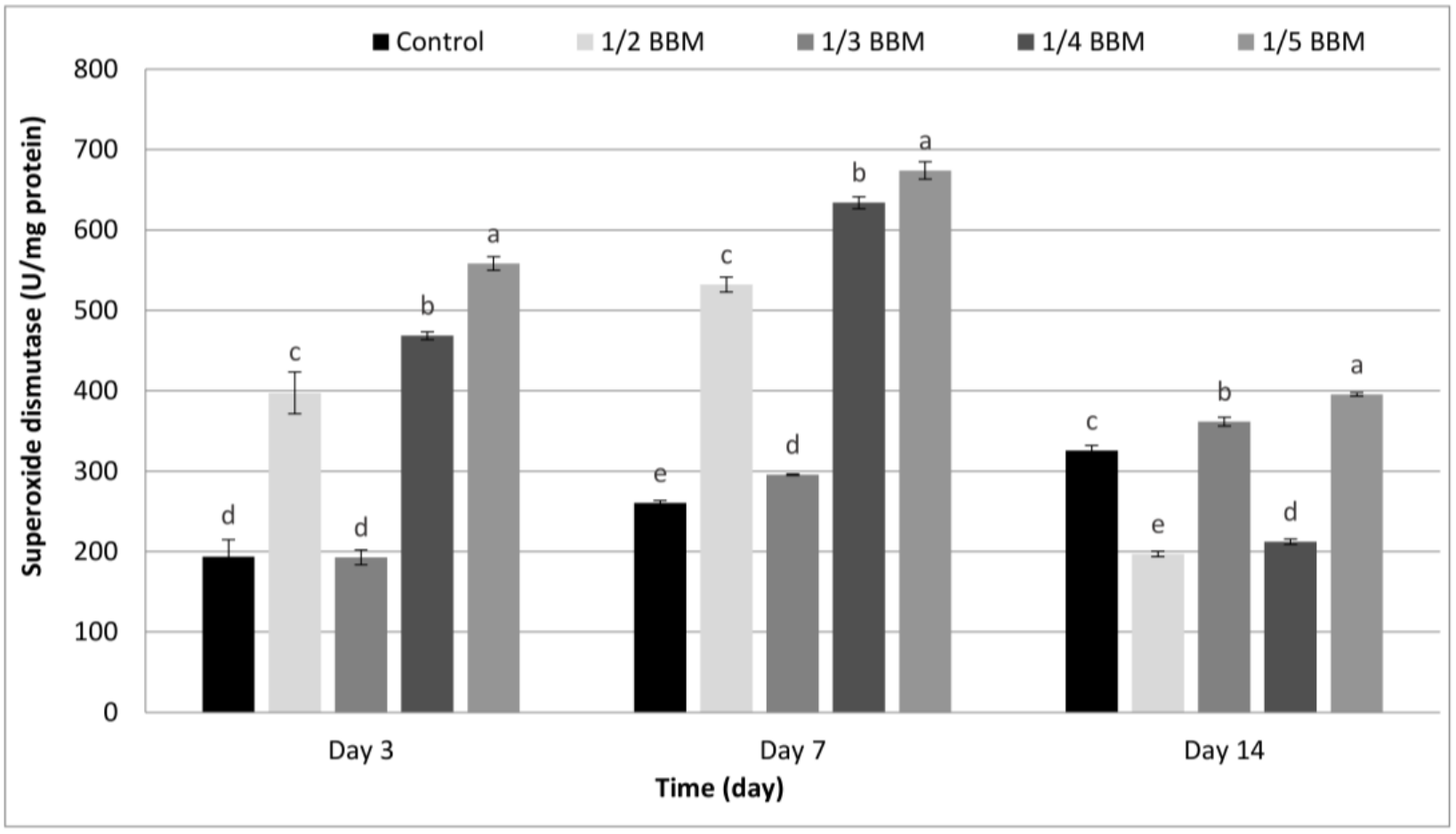
Superoxide dismutase (SOD) activity (U mg^-1^ protein) in *H. lacustris* under graded nutrient dilution over the 14-day cultivation period. Values are means ± standard deviation (SD) of four independent biological replicates (*n* = 4). Different lowercase letters indicate significant differences among treatments within each sampling day according to Duncan’s multiple range test (*p* < 0.05). Treatments were full-strength BBM (control) and 1/2, 1/3, 1/4, and 1/5 of the standard nitrogen and phosphorus concentrations; other medium components were unchanged.

The four antioxidant enzymes exhibited distinct temporal patterns. CAT and APX activities showed a clear peak at day 7 in the high-stress treatments (1/4 and 1/5 BBM), followed by a decline by day 14. In contrast, SOD and POD activities either continued to increase or remained elevated by day 14, particularly in the 1/3 BBM treatment. The later sampling period coincided with marked carotenoid accumulation.

### 3.5. Alterations in total protein content

Total soluble protein content responded to nutrient availability in a biphasic manner (Fig. 11): an initial reduction, then a marked increase in specific stress treatments.

**Fig. 11.**
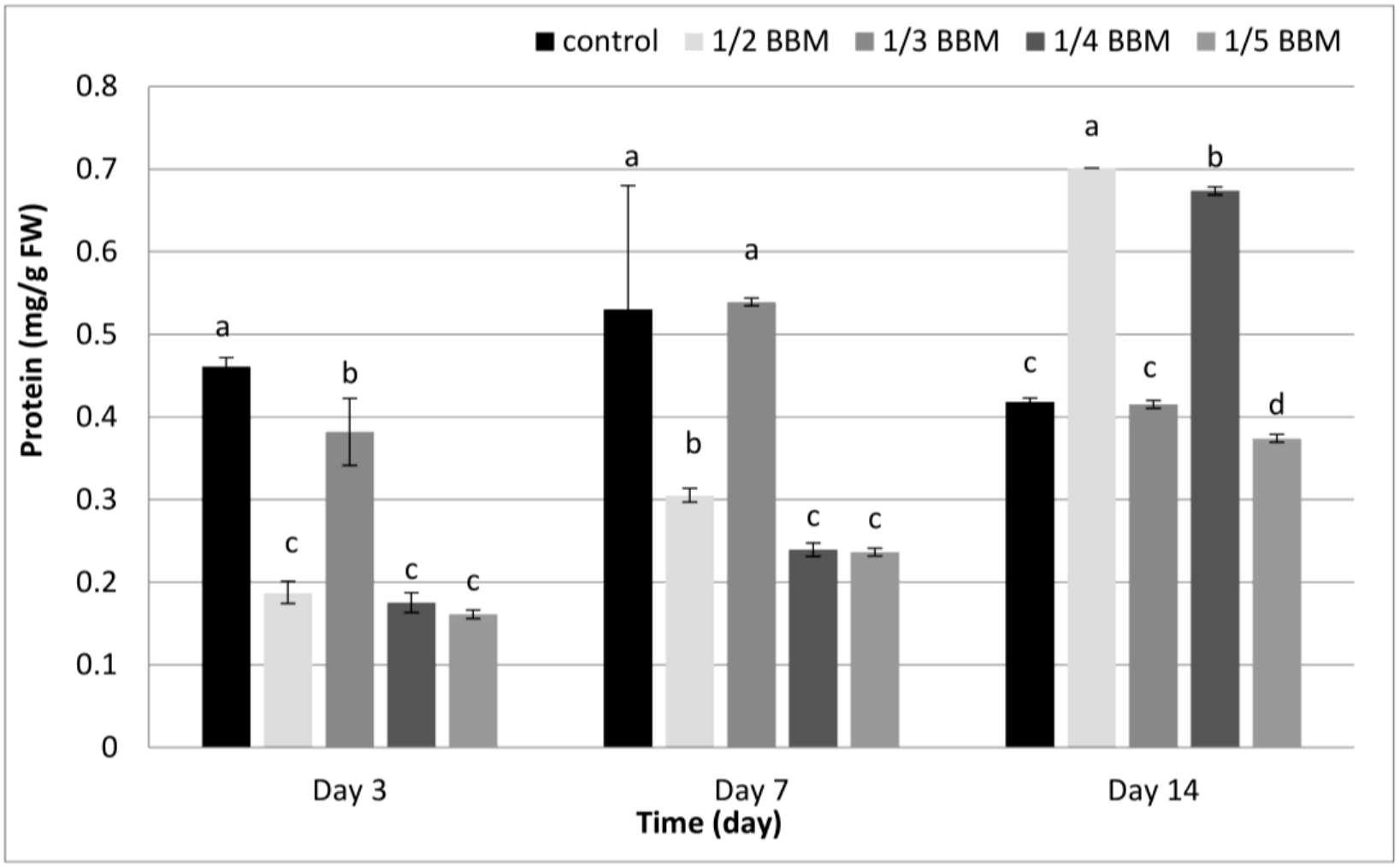
Total soluble protein content (mg g^-1^ FW) in *H. lacustris* under graded nutrient dilution over the 14-day cultivation period. Values are means ± standard deviation (SD) of four independent biological replicates (*n* = 4). Different lowercase letters indicate significant differences among treatments within each sampling day according to Duncan’s multiple range test (*p* < 0.05). FW, fresh weight. Treatments were full-strength BBM (control) and 1/2, 1/3, 1/4, and 1/5 of the standard nitrogen and phosphorus concentrations; other medium components were unchanged.

On day 3, the control group maintained a relatively high protein level (0.46 mg g^-1^ FW), while the stress-treated groups exhibited a significant reduction, particularly in the 1/4 and 1/5 BBM treatments (0.18 and 0.16 mg g^-1^ FW, respectively). The 1/3 BBM treatment (0.38 mg g^-1^ FW) showed a moderate reduction. By day 7, the divergence among treatments became most pronounced, with the control and 1/3 BBM treatments showing the highest protein levels (0.53 and 0.54 mg g^-1^ FW, respectively), while the 1/4 and 1/5 BBM treatments remained at lower levels (0.24 mg g^-1^ FW). By day 14, the 1/2 BBM treatment reached the highest numerical value (0.70 mg g^-1^ FW), followed closely by the 1/4 BBM group (0.67 mg g^-1^ FW). In contrast, the most severe stress condition (1/5 BBM) did not show this increase, remaining at a lower level (0.37 mg g^-1^ FW), statistically comparable to the control (0.42 mg g^-1^ FW).

### 3.6. Kinetics of astaxanthin accumulation under nutritional stress

The temporal dynamics of astaxanthin biosynthesis were monitored under different nutritional stress treatments (Fig. 12). A biphasic pattern was observed, in which the timing of induction depended on stress severity, while the final yield varied significantly across treatments.

**Fig. 12.**
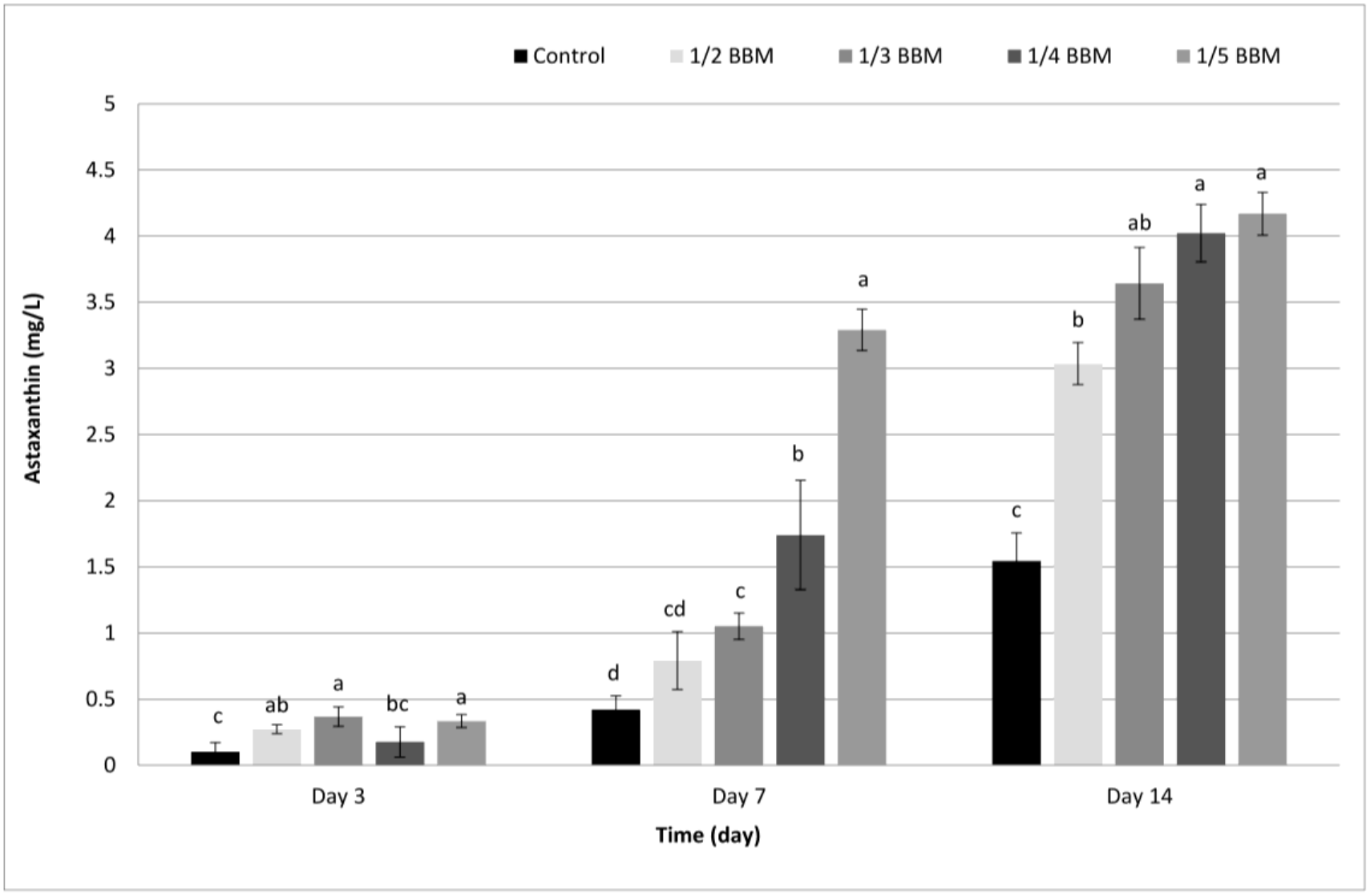
Astaxanthin content (mg g^-1^ FW) in *H. lacustris* under graded nutrient dilution over the 14-day cultivation period. Values are means ± standard deviation (SD) of four independent biological replicates (*n* = 4). Different lowercase letters indicate significant differences among treatments within each sampling day according to Duncan’s multiple range test (*p* < 0.05). FW, fresh weight. Treatments were full-strength BBM (control) and 1/2, 1/3, 1/4, and 1/5 of the standard nitrogen and phosphorus concentrations; other medium components were unchanged.

At the first sampling point (day 3), astaxanthin concentrations were negligible and statistically uniform across all groups. By day 7, a clear stress-dependent divergence emerged. The 1/5 BBM treatment showed the highest astaxanthin accumulation (3.29 mg g^-1^ FW), followed by the 1/4 BBM treatment (1.74 mg g^-1^ FW). The 1/3 BBM treatment (1.05 mg g^-1^ FW) and the 1/2 BBM treatment (0.79 mg g^-1^ FW) showed moderate levels, while the control exhibited the lowest accumulation (0.42 mg g^-1^ FW).

The most notable change occurred on day 14. While the control group showed only a modest increase (1.55 mg g^-1^ FW), all nutritional stress treatments showed a substantial surge in astaxanthin production. The highest numerical values were recorded in the 1/5 and 1/4 BBM treatments (4.17 and 4.02 mg g^-1^ FW, respectively), followed by the 1/3 BBM (3.64 mg g^-1^ FW) and 1/2 BBM (3.04 mg g^-1^ FW) treatments. The highest numerical value was observed in the 1/5 BBM treatment.

### 3.7. Biomass dynamics under nutritional stress

Biomass accumulation differed among treatments depending on cultivation stage (Fig. 13). On day 3, the control group exhibited the highest biomass (20.59 mg L^-1^), while the stress-treated groups showed lower values. In the control treatment, biomass decreased from 20.59 mg L^-1^ on day 3 to 12.60 mg L^-1^ on day 14, despite an approximately threefold increase in cell number over the same period. The 1/4 BBM treatment (16.24 mg L^-1^) and the 1/2 BBM treatment (19.37 mg L^-1^) showed moderate biomass, while the 1/3 and 1/5 BBM treatments exhibited the lowest values (11.34 and 11.31 g L^-1^, respectively). As the cultivation progressed to day 14, the disparity diminished. The biomass values across most treatments converged to a similar range (11.23–14.30 g L^-1^), and none of the stress treatments resulted in a biomass yield significantly higher than the control (12.60 g L^-1^) at the end of the period. The 1/2 BBM treatment showed the highest biomass among stressed treatments (14.30 g L^-1^), while the 1/5 BBM treatment showed the lowest (11.23 g L^-1^).

**Fig. 13.**
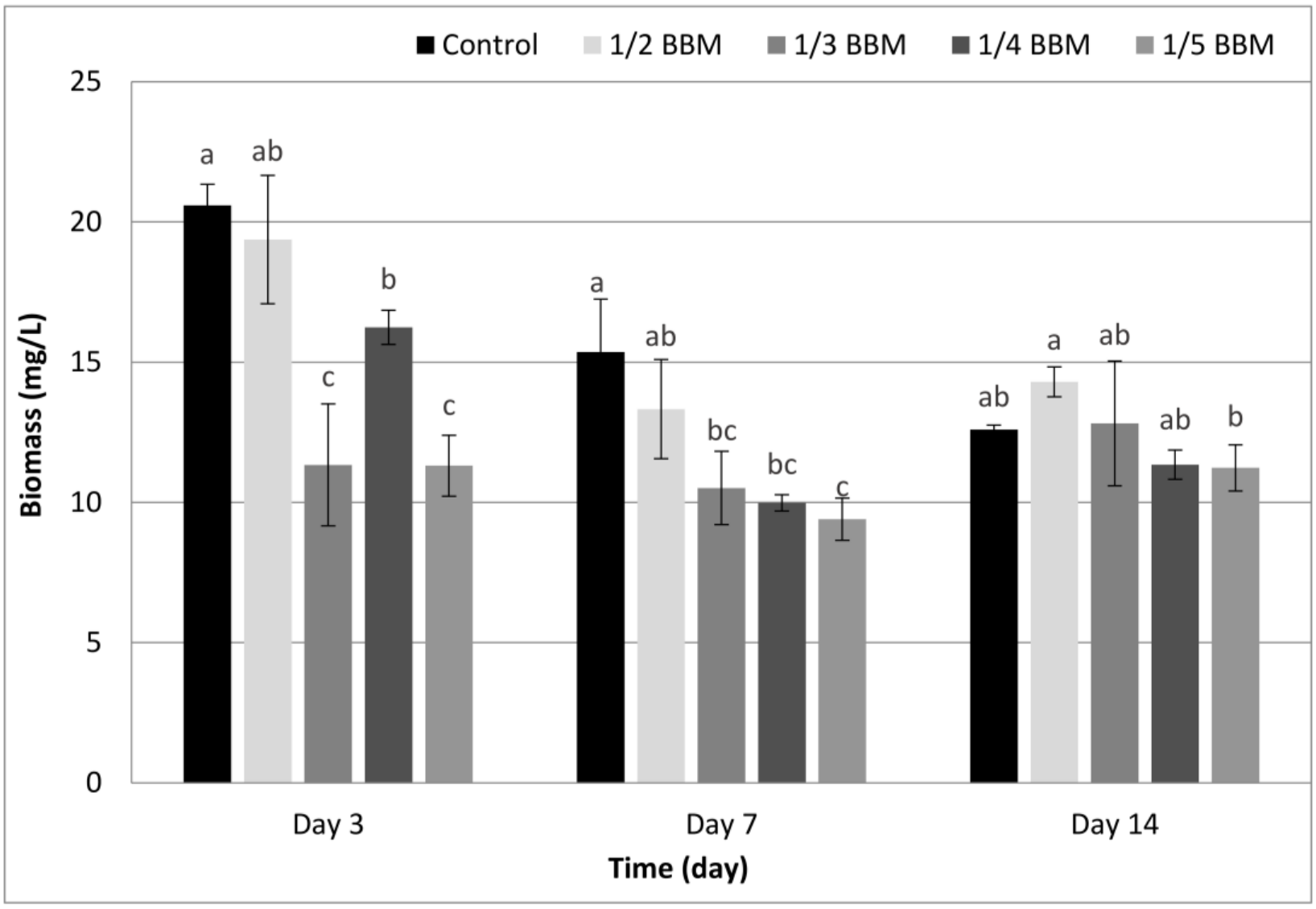
Biomass concentration (g L^-1^) in *H. lacustris* under graded nutrient dilution over the 14-day cultivation period. Values are means ± standard deviation (SD) of four independent biological replicates (*n* = 4). Different lowercase letters indicate significant differences among treatments within each sampling day according to Duncan’s multiple range test (*p* < 0.05). Treatments were full-strength BBM (control) and 1/2, 1/3, 1/4, and 1/5 of the standard nitrogen

On day 14, the stress treatments showed biomass levels statistically comparable to or lower than the control, while their astaxanthin content was up to approximately 2.7-fold that of the control.

## 4. Discussion

The metabolic reconfiguration of *H. lacustris* in response to nutritional deprivation represents a complex survival strategy that enables the alga to cope with unfavorable environmental conditions through a combination of morphological, physiological, and biochemical adaptations (Ma et al., 2023). In the present study, graded nutrient dilution (1/2 to 1/5 of the standard BBM nitrogen and phosphorus concentrations) was employed to systematically investigate the threshold effects of nitrogen and phosphorus limitation on growth, pigment accumulation, antioxidant enzyme activities, and astaxanthin production.

One of the most striking observations was the inverse relationship between cell density and biomass accumulation under severe nutrient limitation. The 1/5 BBM treatment resulted in the highest cell density (≈155 cells mL^-1^ on day 14); however, this increase in cell number was not accompanied by a corresponding increase in final biomass. This apparent discrepancy may reflect a shift in reproductive strategy under acute nutrient limitation. Under these conditions, *H. lacustris* may prioritize rapid multiple fission, producing smaller aplanospores rather than investing resources in the enlargement of vegetative cells (Boussiba and Vonshak, 1991). This population survival strategy favors the production of numerous propagules over individual cell size, increasing the chances that some cells will survive the adverse period. Similar responses have been reported in other microalgae under stress conditions, where cell division continues at the expense of biomass accumulation (Liu et al., 2026).

The differential responses of chlorophyll *a* and chlorophyll *b* to nutrient stress reflect a finely tuned photoprotective mechanism. Chlorophyll *b*, the primary light-harvesting antenna pigment, was steadily downregulated across all treatments, declining by 49% from day 3 to day 7. This antenna downsizing reduces the risk of photo-oxidative damage when the Calvin cycle is stalled by nutrient limitation, as nitrogen starvation has been shown to inhibit chlorophyll biosynthesis and accelerate chlorophyll *b* degradation (Scibilia et al., 2015). In contrast, chlorophyll *a* showed a partial recovery in the late phase (day 14), suggesting that the cell retains sufficient reaction-center capacity to sustain cyclic electron flow and generate ATP for carotenoid biosynthesis.

This is consistent with the observation that nitrogen starvation can induce cyclic electron transport around photosystem I, which is likely associated with chlorophyll *a*-containing reaction centers (Scibilia et al., 2015). The surge in total carotenoids, particularly in the 1/4 and 1/2 BBM treatments (reaching ≈9.9 and 9.5 mg g^-1^ FW, respectively), is consistent with the well-established role of carotenoids as photoprotective agents that quench singlet oxygen and other ROS (Yong and Lee, 1991; Lemoine and Schoefs, 2010; Chekanov et al., 2016). The progressive color shift from green to red coincided with the decline in chlorophyll content and the accumulation of astaxanthin-rich lipid droplets, reflecting a well-documented morphological transformation in *Haematococcus* species under stress conditions (Boussiba and Vonshak, 1991). The temporal patterns of antioxidant enzyme activities revealed a coordinated defense strategy with a clear hierarchy in time. On day 7, SOD activity peaked in the high-stress treatments (1/4 and 1/5 BBM) and CAT activity peaked in the 1/4 BBM treatment, while APX activity reached its maximum in the 1/5 BBM treatment (138.44 U mg^-1^ protein). This synchronized increase reflects the initial cellular response to oxidative stress, in which enzymatic antioxidants are rapidly upregulated to detoxify ROS generated by disruption of photosynthetic electron transport (Liu et al., 2010). By day 14, however, CAT and APX activities declined, coinciding with the marked accumulation of carotenoids. This metabolic shift from enzymatic to non-enzymatic defense is energetically advantageous, as maintaining a carotenoid-based protective system requires less nitrogen than sustaining the corresponding enzymatic machinery (Wang et al., 2004). Similar patterns have been observed in *H. lacustris* under high light and salt stress, where the transition from enzymatic to non-enzymatic antioxidant defense marks the completion of the stress adaptation process (Khorshidi et al., 2022). The differential response of SOD and POD compared with CAT and APX is noteworthy. While CAT and APX activities decreased sharply by day 14, SOD and POD either continued to increase or remained elevated, particularly in the 1/3 BBM treatment. This suggests that different ROS may be neutralized through distinct mechanisms, with superoxide radicals requiring sustained scavenging even after the establishment of the carotenoid shield (Liu et al., 2010).

TPC and flavonoid content showed a clear suppression under nutrient stress, with the control group exhibiting the highest values during the early and mid-phases. On day 3, TPC decreased progressively with stress intensity, from 6.24 mg GAE g^-1^ FW in the control to 3.68 mg GAE g^-1^ FW in the 1/5 BBM treatment. This pattern suggests a metabolic trade-off between the shikimate pathway, which produces phenolics, and the MEP pathway, which produces carotenoids and astaxanthin (Mularczyk et al., 2020). When nitrogen and carbon precursors are limited, *H. lacustris* appears to prioritize the MEP pathway, as astaxanthin offers superior membrane stabilization and singlet-oxygen quenching compared with soluble phenols (Khorshidi et al., 2022). By contrast, enhanced phenylalanine ammonia-lyase activity has been reported under other stressors, indicating that phenolic accumulation is associated with specific stress conditions rather than with general nutrient limitation (Hassanpour, 2026).

Perhaps the most notable finding of this study is the relationship between nutrient dilution and astaxanthin accumulation. On day 14, all nutrient-limited treatments showed substantially higher astaxanthin levels than the control, with the 1/5 and 1/4 BBM treatments reaching 4.17 and 4.02 mg g^-1^ FW, respectively. Notably, the 1/2 BBM treatment also achieved high astaxanthin accumulation (3.04 mg g^-1^ FW), demonstrating that moderate stress is sufficient to trigger the carbon overflow response without causing excessive damage (Xing et al., 2025). The carbon overflow hypothesis provides a coherent explanation for this phenomenon (Gu et al., 2025). Under nitrogen starvation, the cell loses the ability to synthesize the nitrogen-rich macromolecules, such as proteins and nucleic acids, that are needed for division, but photosynthesis continues, fixing carbon regardless. This surplus carbon is redirected into nitrogen-free, energy-dense compounds such as astaxanthin and storage lipids, thereby restoring the C/N balance. This interpretation is supported by the observation that astaxanthin accumulation was not a by-product of increased cell numbers but rather resulted from metabolic reallocation within existing cells (Zhao et al., 2025).

The convergence of biomass yields across treatments at day 14, despite divergent astaxanthin levels, reinforces this interpretation. The 1/2 BBM treatment, which achieved the highest biomass among stressed treatments (14.30 g L^-1^), also showed substantial astaxanthin accumulation (3.04 mg g^-1^ FW). This suggests that mild-to-moderate nutrient dilution (1/2 and 1/4 BBM) offers an optimal balance between biomass conservation and pigment hyper-accumulation, while excessive stress (1/5 BBM) may compromise photosynthetic capacity and limit carbon availability for biomass and total carotenoid accumulation (Mularczyk et al., 2020). The concurrent decrease in biomass and increase in cell number in the control treatment may indicate that cell division occurred without a proportional increase in cellular biomass, potentially reflecting a reduction in average cell size as the culture progressed. The biphasic pattern of total soluble protein, an initial decline followed by recovery in the 1/2 and 1/4 BBM treatments, reflects the cellular response to nitrogen limitation. The early decline likely results from degradation of vegetative proteins to release nitrogen for essential functions (Gu et al., 2025). The later recovery in moderate stress treatments may represent de novo synthesis of stress-specific proteins required for cyst maturation and astaxanthin biosynthesis (Wang et al., 2004). Notably, the 1/5 BBM treatment recovered far less than the moderate-stress treatments, which may indicate that severe stress constrains the protein synthesis machinery itself and so marks a practical limit to the useful intensity of nutrient limitation (Wang et al., 2004).

The findings of this study have significant implications for industrial astaxanthin production. The graded nutrient dilution approach offers a simple, cost-effective strategy for enhancing astaxanthin yields without requiring additional energy-intensive stressors such as high light or extreme temperatures. The identification of the 1/2 and 1/4 BBM treatments as optimal for balancing biomass and astaxanthin production provides a practical guideline for two-stage cultivation systems (Mularczyk et al., 2020; Gu et al., 2025). Moreover, the observed shift from enzymatic to non-enzymatic antioxidant defense offers a useful biomarker for optimizing harvest timing: peak astaxanthin accumulation coincides with the decline in antioxidant enzyme activities, suggesting that harvesting at this transition point could maximize pigment recovery (Khorshidi et al., 2022).

This study has several limitations. First, spectrophotometric quantification of astaxanthin should be complemented by high-performance liquid chromatography to distinguish astaxanthin from other carotenoids. Second, the absence of gene expression data limits our understanding of the molecular mechanisms underlying the observed responses. Future studies should investigate the expression of key genes involved in astaxanthin biosynthesis, including *crtR-b* and *bkt*, under graded nutrient stress (Marcolungo et al., 2024). Furthermore, quantifying the relative proportions of flagellated vegetative cells and thick-walled aplanospores, while validating the completeness of pigment extraction, would help distinguish actual changes in astaxanthin accumulation from variations in extraction efficiency. Finally, evaluating the optimal nutrient dilution conditions (1/2 and 1/4 BBM) in pilot-scale photobioreactors would help assess their potential for industrial astaxanthin production (Mularczyk et al., 2020).

## 5. Conclusions

In conclusion, controlled nutrient dilution effectively enhanced astaxanthin production in *H. lacustris* by redirecting metabolism from biomass growth toward carotenoid accumulation. Mild-to-moderate nutrient limitation (1/2 and 1/4 BBM) provided the best balance between biomass retention and astaxanthin accumulation, while the decline in antioxidant enzyme activity indicated optimal harvest timing. Overall, graded dilution offers a simple, cost-effective, and scalable strategy for industrial astaxanthin production and provides a practical basis for two-stage cultivation systems. Future studies should further investigate the underlying molecular mechanisms and validate this approach at pilot scale.

## Acknowledgements

This work was conducted at the University of Tabriz. The authors thank the staff of the Cell and Molecular Biology Laboratory for technical support.

## Declaration of generative AI and AI-assisted technologies in the manuscript preparation process

During the preparation of this manuscript, ChatGPT (OpenAI) was used to assist with journal-specific formatting, reference-style conversion, limited editorial revisions, and drafting Highlights. The authors are responsible for reviewing and editing the assisted material and take full responsibility for the content of the published article.

## CRediT authorship contribution statement

**Sara Ghasemi:** Investigation, Methodology, Formal analysis, Data curation, Visualization, Writing – original draft; **Elham Mohajel Kazemi:** Conceptualization, Supervision, Writing – review & editing; **Somayeh Zarezadeh:** Investigation, Writing – review & editing, Data curation; **Ali Movafeghi:** Conceptualization, Supervision, Writing – review & editing.

## Data availability

The datasets generated and analyzed during the current study are available from the corresponding author on reasonable request.

## Abbreviations

ANOVA: analysis of variance
APX: ascorbate peroxidase
ATP: adenosine triphosphate
BBM: Bold’s Basal Medium
BSA: bovine serum albumin
CAT: catalase
C/N: carbon-to-nitrogen ratio
DMSO: dimethyl sulfoxide
DW: dry weight
FW: fresh weight
GAE: gallic acid equivalents
LED: light-emitting diode
MEP: methylerythritol 4-phosphate
NBT: nitroblue tetrazolium
OD: optical density
POD: peroxidase
PVPP: polyvinylpolypyrrolidone
QE: quercetin equivalents
ROS: reactive oxygen species
SD: standard deviation
SOD: superoxide dismutase
TPC: total phenolic content
UV–Vis: ultraviolet–visible.

